# OnKoLoop: A Multi-Agent Framework for Evidence-Grounded Hypothesis Generation in Oncology

**DOI:** 10.64898/2026.12.27.777024

**Authors:** Pallavi Surana, Abhijit Chunduru, Nalin Gupta, SaiKamalaksha Nimishakavi, Tarak N. Nandi, Alexis Rodriguez, Sean Kraus, Kunle Odunsi, Ravi K. Madduri

## Abstract

**Motivation:** Large language models (LLMs) can generate biomedical hypotheses, but the evidence supporting these hypotheses is often limited. Identifying where this limitation arises remains challenging because most systems evaluate only the final output. We investigated whether locally hosted, open-weight models can generate evidence-grounded hypotheses comparable to those of hosted models and which stages of the generation process influence evidential support.

**Results:** We developed OnKoLoop, a modular multi-agent framework that generates competing hypotheses and links each to source claims and supporting or contradicting evidence. Fourteen language models were evaluated on SciFact (200 claim–abstract pairs) and BioDSA-1K (59 hypothesis-validation tasks). Twelve models subsequently generated 256 hypotheses across three independent replicates using a published *IDO1* inhibition study. A fixed LLM judge, blinded to model identity, evaluated each hypothesis across six dimensions.

Model performance varied less on SciFact (macro-F1 0.79–0.89) than on BioDSA-1K (0.31–0.63). Hosted models outperformed local models by an average of 0.069 (95% CI 0.041–0.098) on the evaluation rubric. However, the highest-scoring local model matched one hosted model. Evidential support was the lowest-scoring dimension across all twelve models (mean 0.36), despite high falsifiability scores (mean 0.84). Evidential support correlated strongly with the number of claims extracted from the source paper (*r* = 0.80) and weakly with the proportion of retrieved evidence labelled as supporting (*r* = 0.07). The automated judge agreed with the expert majority in 19 of 26 decisive comparisons (73%, 95% CI 54–86%). Both ranked the same hypothesis and model first. These findings identify claim extraction as a potential target for improving evidence-grounded hypothesis generation.

**Availability and implementation:** OnKoLoop is implemented in Python and supports locally hosted open-weight models through Ollama and hosted models through API endpoints. Source code, Conda environments, tutorial notebooks and reproducibility scripts are available at https://github.com/pallavisurana1/OnKoLoop. The analyses presented here are available in experiments/manuscript2026.

## 1. Introduction

The growing volume of biomedical literature makes it increasingly difficult for researchers to synthesize evidence and identify alternative explanations for published findings (Zhang et al., 2025a; Luo et al., 2025). Large language models (LLMs) offer opportunities to address this challenge by retrieving scientific literature, generating competing hypotheses and proposing experimental designs. Recent systems, including Kosmos, Biomni, Robin and AutoScientist, use specialized agents to coordinate these tasks (Mitchener et al., 2025; Huang et al., 2026; Ghareeb et al., 2025; Gao et al., 2026).

Despite these advances, generating a hypothesis is only the first step in scientific discovery. LLM-generated hypotheses often lack sufficient supporting evidence, methodological detail and reproducible procedures for validation (Abdel-Rehim et al., 2025; Gao et al., 2026). Many existing systems approach hypothesis generation as a single-turn task, producing a small set of alternatives from a given prompt (Zhou et al., 2024; Liu et al., 2024). These systems rarely document rejected hypotheses, explain why they were rejected, distinguish novel ideas from reformulations of earlier hypotheses, or adapt their search strategies when progress stalls. These limitations make it difficult to trace how hypotheses evolve, assess their novelty and determine whether the available evidence supports them (Zhang et al., 2025b).

Hypothesis development is an iterative process in which competing explanations are proposed, evaluated against available evidence, tested, and revised or rejected. An AI co-scientist should preserve this history, document the evidence supporting each hypothesis, and enable reproducible computational testing (Gottweis et al., 2026; Huang et al., 2026).

Reproducibility, cost, and confidentiality present additional challenges. First, many agentic frameworks rely on ad-hoc analysis scripts generated by LLMs. These scripts may lack explicit software dependencies, tool versions, execution histories, and sufficient provenance for replication across computational environments (Vangala et al., 2025). Second, repeated generate–evaluate–revise cycles can become economically prohibitive when every interaction depends on per-token access to hosted frontier models. Third, transmitting unpublished manuscripts, proprietary findings, or sensitive biological datasets to external APIs is unacceptable for many academic, clinical, and commercial laboratories. These limitations motivate a framework that supports iterative scientific reasoning on secure, local, and cost-effective infrastructure (Li et al., 2026; Turner, 2024; Karim et al., 2025).

We present **OnKoLoop**, a locally deployable multi-agent framework that separates hypothesis generation from computational analysis. OnKoLoop supports local inference through Ollama (Ollama Team, 2023), allowing source documents, intermediate outputs, and proprietary datasets to remain within the institution’s computing environment.

Rather than producing disposable analysis code, the system delegates computational testing to established, reproducible bioinformatics platforms. These include Galaxy via the Orbit agent interface, standard Nextflow/nf-core pipelines, and domain-specific agent skill libraries such as ClawBio. These platforms provide curated and versioned tools, community-validated executable workflows, executable agent skill definitions, automatically recorded histories, and detailed provenance, allowing each experiment to be reproduced, inspected, and linked to the hypothesis that motivated it (Baker et al., 2026; The Galaxy Community, 2026; Langer et al., 2025; Ewels et al., 2020; Corpas, 2026). Each hypothesis is linked to its corresponding source claim and relevant retrieved passages. These passages are quoted verbatim and labelled as supporting, contradicting, or neutral, forming an evidence graph that allows researchers to trace the basis of each hypothesis. The present study evaluates hypothesis generation and evidence grounding. The computational execution stages are implemented but were not evaluated here.

The reasoning process is organized around a five-agent pipeline: *Generator, Requirements, Provider, Executor*, and *Summarizer*. The *Generator* reads source literature, extracts a ledger of source claims, and directs domain agents to propose competing hypotheses against assigned claims. Scoring is deliberately excluded from generation: hypotheses are written with judging deferred and are subsequently scored in a separate pass by a single fixed judge, which is never one of the evaluated models and is blinded to the model that produced each hypothesis. *Requirements* determines what data and analysis each hypothesis needs, optionally grounding its reasoning in a local knowledge graph, OptimusKG (190K nodes, 21.8M edges) (Vittor et al., 2026), which integrates entities across molecular, anatomical, clinical, and environmental domains. Querying it rather than selecting from a fixed catalog preserves open-ended data discovery. *Provider* is the network-facing agent for data requests. It satisfies them from a pre-staged local data lake first, falling back to open-web retrieval only on a miss. *Executor* tests the hypothesis, writing code for analysis and invoking an optional self-hosted Galaxy instance for state-of-the-art bioinformatics workflows, combining code-generation flexibility with a pre-existing tool library. *Summarizer* gives a per-hypothesis verdict in a final result set. The latter three stages are implemented but are not exercised in the present study.

We evaluate the generation and grounding path on two established benchmarks and one clinical source paper. Fourteen language models were assessed on SciFact and BioDSA-1K; twelve of these subsequently generated hypotheses from a window-of-opportunity *IDO1* inhibition trial (Odunsi et al., 2022) across three independent replicates, yielding 256 hypothesis cards, all of which were scored by the fixed blinded judge and a subset of which were additionally reviewed by domain experts. Four major findings emerge. First, claim verification is near-saturated and no longer discriminates between models, whereas hypothesis validation against real cohorts does. Second, locally hosted open-weight models trail institution-hosted models by only a small margin, and the best local model matches a hosted model outright. Third, evidential support was the lowest-scoring dimension across all models and was strongly associated with the number of claims extracted from the source paper. In contrast, the proportion of retrieved evidence labelled as supporting showed little association with evidential support. Fourth, blinded domain experts agree with the judge on the leading hypothesis card and the leading system, but not card by card, which limits what an automated AI judge can be relied on to decide.

## Related work

Systems for automated scientific reasoning divide roughly into executable-experiment approaches, which evaluate hypotheses through computation (Gao et al., 2026; Valmeekam et al., 2024), and literature-grounded approaches, which derive them from data patterns or paper summaries (Zhou et al., 2024; Liu et al., 2024). Both are usually judged on the quality of the final hypothesis rather than on the trajectory by which alternatives were proposed, rejected and revised, and recent benchmarks argue that end-to-end reliability and benchmark accuracy are distinct properties (Ding et al., 2025; Liu et al., 2026; Li and Ho, 2026; Kirgis et al., 2026). OnKoLoop follows the multi-agent pattern of Vig et al. (2025) and Gao et al. (2026) but retains every stage’s inputs and outputs as structured artifacts, which is what makes the per-stage measurements in Section 4 possible. Where conventional retrieval-augmented generation supplies passages as context without recording which passage supports which claim (Lewis et al., 2020; Borgeaud et al., 2022), OnKoLoop records the assignment explicitly. The closest systems are Biomni (Huang et al., 2026) and open reimplementations of the AI co-scientist (Gottweis et al., 2026), both of which generate hypotheses. A fair comparison requires matching output schemas and prompts across harnesses, since a system that is not asked for a competing alternative and a decisive test will be scored as lacking them; we therefore report OnKoLoop’s stages here and leave the harness comparison to future work. (Detailed explanation in Supplementary Section S1).

## 2. Methods

### 2.1. System Overview

OnKoLoop is a local multi-agent framework for generating and testing biomedical hypotheses from scientific documents and user-provided data. It produces ranked hypotheses, supporting and contradicting evidence, blinded judge scores, computational results for testable hypotheses, and run-level provenance artifacts. The overall flow is shown in Figure 1.

**Figure 1.**
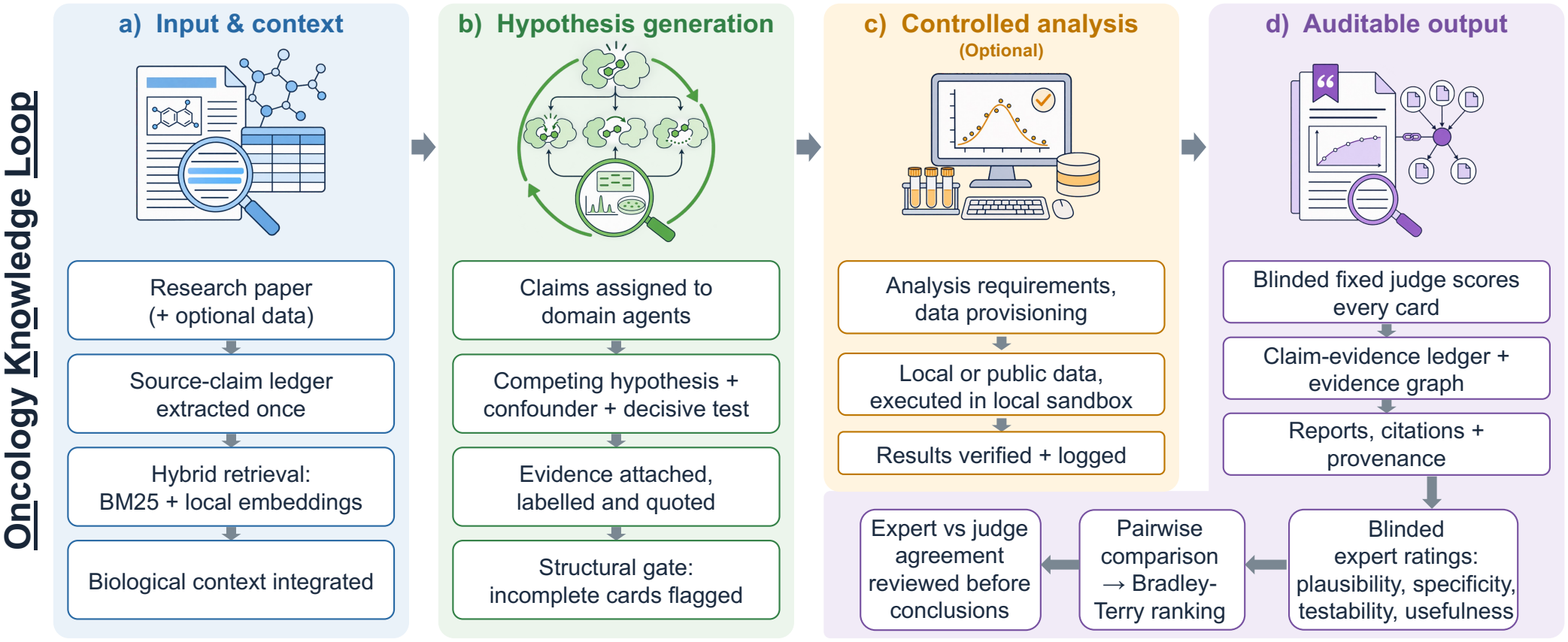
The Oncology Knowledge Loop. (a) A source paper, optionally paired with data, is chunked and indexed for hybrid retrieval, and a source-claim ledger is extracted once and shared by every agent. (b) Ledger claims are assigned to domain agents deterministically; each agent emits a competing hypothesis with the confounder to rule out and a decisive test, attaches evidence that is labelled and quoted rather than summarized, and passes a deterministic structural gate. (c) The analysis path is optional and is not exercised in this study. (d) A fixed judge scores every card blind, and a subset is reviewed by domain experts whose pairwise choices are fitted with a Bradley–Terry model and compared against the judge.

The system separates hypothesis generation from computational testing, and separates both from scoring. Generation agents propose scientific directions from the source material. Selected hypotheses are translated into analysis specifications and tested against staged data using local Python tools or, when available, compatible Galaxy, ClawBio, or Nextflow tools and workflows. The present study exercises the generation, grounding, and scoring stages; the analysis stages of Section 2.5 are implemented but not run here.

### 2.2. Document Processing and Retrieval

Input documents are divided into overlapping word-based passages. Chunk size, overlap, and retrieval depth are configurable. Every run reported here uses the shipped defaults: 320-word chunks with 60-word overlap and a retrieval depth of eight passages per hypothesis from the source document. Source-passage retrieval is capped at eight items per hypothesis, so every model receives the same volume of material from the paper. The optional literature stage adds items on top of that cap, bringing each card to *∼*11 evidence items in total.

OnKoLoop uses hybrid retrieval, combining BM25 lexical matching with semantic similarity from locally generated embeddings; the two rankings are fused by reciprocal rank. Retrieved passages provide evidence and context for hypothesis generation and review, and each is recorded with its origin: the source paper itself, the paper’s citation-graph neighbours, or literature independent of it. Only the last is treated as independent evidence. When enabled, an optional literature stage queries Semantic Scholar and Europe PMC; in the runs reported here it returned 243 and 42 records respectively. This stage is disabled for offline runs. No source document is transmitted. When literature retrieval is enabled, only query phrases and key concepts used to identify existing biomedical records leave the local environment.

### 2.3. Source-Claim Ledger

Before any hypothesis is generated, the source document is converted into a ledger of discrete claims. Each entry records the claim statement, its scope, a claim type, a verbatim excerpt from the source, and any caveat the text attaches to it. The ledger is built once per run and supplied unchanged to every downstream agent, so that competing hypotheses are comparable against the same representation of the paper rather than against independent readings of it.

The ledger is the unit to which hypotheses and evidence are subsequently anchored, and its size varies substantially across models on the same document. Because retrieval is conditioned on the claim an agent has been assigned, the ledger bounds what the later stages can ground a hypothesis in; Section 4 quantifies this.

### 2.4. Multi-Agent Hypothesis Generation

Alongside the fixed pipeline stages, OnKoLoop selects a configurable set of four to six domain-specialized generation agents from a catalog including cancer biology, genomics, immunology, computational biology, systems biology, biochemistry, clinical translation, and critical review. Claims from the ledger are assigned to agents deterministically rather than by instructing a model to diversify, and each agent’s output is checked against the claim it was given.

Each generation agent proposes hypotheses from a distinct scientific perspective. A hypothesis contains a scientific statement, an alternative explanation, a proposed mechanism, predictions, assumptions, the confounder that must be ruled out, and a decisive test. An Evidence agent retrieves relevant passages and labels each as supporting, contradicting, or neutral, requiring a verbatim quotation in support of any non-neutral label.

A rule-based check assesses each hypothesis card for structural completeness. Incomplete cards and those reconstructed from unparsed text are retained for auditing and excluded from the final ranking. Scoring is deliberately separated from generation. In phase one, cards are written with judging deferred, so that each generation job holds only the model under test. In phase two, a single fixed judge scores every card on novelty, feasibility, support, falsifiability, specificity, and risk. The judge is chosen before any run and never changed, is never one of the evaluated models, never scores a card produced by its own model, and sees cards shuffled across models and replicates with no indication of origin. The six dimensions are combined with fixed weights to rank hypotheses: support 0.22, novelty and falsifiability 0.18 each, feasibility and specificity 0.16 each, and inverted risk 0.10. Hypotheses, evidence, gate outcomes, and judge scores are retained in structured run log files.

### 2.5. Requirements, Data Provisioning, and Analysis

The stages in this section are implemented and available but are not exercised in the present study; they are described because they define the boundary of what the reported results do and do not cover.

For selected hypotheses, a requirements stage defines the needed data, comparison groups, expected outputs, and decision-relevant metrics. A provisioning stage stages user-provided data and, when permitted, obtains necessary public companion data while recording source and file-level provenance.

The analysis stage selects an execution route appropriate to the task. Standard analyses may use Galaxy or Nextflow pipelines through capability-based tool or workflow discovery, in which candidate tools are checked for compatible datatypes and input contracts. Private analyses such as bulk RNA-seq can be executed locally in Python using validated statistical backends, including PyDESeq2 for differential expression. Three execution policies govern how this stage may satisfy a hypothesis’s requirements. Under *validated*, execution is restricted to pre-validated statistical adapters and curated Galaxy or Nextflow tools, and a hypothesis with no matching adapter is not executed. Under *agentic*, the executor always writes and runs its own analysis code. Under *hybrid*, it attempts a validated adapter first and falls back to generated code only when no adapter matches. The three policies share the same requirements, provisioning, and summarizer stages and differ only in how the analysis itself is produced.

Generated code runs in a restricted local sandbox. A run is accepted only when it produces structured metrics derived from processed data. Failed runs retain execution logs and may be retried through a bounded recovery loop using failure-specific feedback. Outputs include result tables, quality-control summaries, figures where applicable, parameter manifests, and structured reports.

Optional biological-context resources, including OptimusKG, the Biomni data lake, and Harmonizome, can support gene resolution, pathway interpretation, and requirements planning. These resources are treated as contextual priors and are not counted as independent statistical validation. They can be accessed through a completed local read-only index or, when explicitly enabled, through bounded online REST queries. If unavailable, the pipeline continues without them, and the run record states which resources were reached.

### 2.6. Security and Provenance

In the local deployment, LLM inference and embedding generation are performed through Ollama. Source documents, hypotheses, and private datasets remain within the local computing environment. The reasoning and execution stages can operate without network access. When public resources are required, acquisition is isolated from the analysis sandbox and recorded in run artifacts, including source URLs, retrieval times, file checksums, validation status, and documented scope limitations. Optional online Harmonizome queries are recorded separately because queried gene symbols leave the local environment.

Each run records model identifiers, judge identity and configuration, input files, retrieved passages, hypotheses, gate outcomes, scores, staged datasets, analysis parameters, execution logs, structured metrics, and output artifacts. When data analysis tools are used, associated tool, workflow, history, and invocation identifiers are retained. Every reported number can therefore be traced to the run that produced it.

### 2.7. Implementation Details

OnKoLoop is implemented in Python and supports local workstations and HPC environments. It combines local Ollama models, BM25 retrieval, dense embeddings, sandboxed code execution, optional Galaxy, ClawBio, or Nextflow integration, and validated local statistical tools. Hosted API endpoints may be substituted for local models where confidentiality permits, and the two arms are reported separately throughout. Software versions, model settings, retrieval settings, and hardware information are recorded for reproducibility.

The reporting layer generates structured Markdown and PDF reports, detailed audit reports, machine-readable result tables, and publication-oriented figures. Figures are exported as vector files. Benchmark collection produces a paper summary, hypothesis-generation and benchmark-reliability figures, and a final multi-page PDF packet. Incomplete benchmarks are labeled as partial rather than omitting failed, canceled, or missing runs.

## 3. Evaluation Protocol

### 3.1. Controlled Model Benchmark

The evaluation proceeds in two stages, and the two measure different properties. First, every model is scored on two established benchmarks with the source paper, retrieval configuration, prompts, and scoring code held fixed. SciFact (Wadden et al., 2020) tests whether a model can decide if a claim is supported, contradicted, or unaddressed by a cited abstract; we use the development set with oracle abstracts, so retrieval is not evaluated. BioDSA-1K (Wang et al., 2025) tests hypothesis validation against real cBioPortal cohorts, where the model must analyse the linked study files and return supported, not supported, or not verifiable. Every model receives the same label-stratified subset. Unparseable predictions are scored as the uninformative class rather than discarded, so a model cannot improve its score by failing to answer.

Second, each model generates hypotheses from a single source paper across three independent replicates. Generation and scoring are separated: phase one writes hypothesis cards with judging deferred, so each job holds only the model under test, and phase two scores every card with one fixed judge. The judge is chosen before any run and never changed. It is not one of the evaluated models, it never scores a card written by its own model, and it sees cards shuffled across models and replicates with no indication of origin.

Benchmark results and judge scores are reported separately and are not combined into a single ranking, since adjudicating a claim written by someone else and composing a well-grounded claim are distinct capabilities. The judge is Nemotron 3 Super 120B. It is not among the twelve models evaluated for hypothesis generation.

### 3.2. Evaluation Metrics

Benchmark performance is macro-F1 over the three decision classes, which weights the rare classes equally with the common one. For BioDSA-1K we also separate the two ways of being wrong, because they carry different costs in practice: a type I error accepts a hypothesis the data do not support, and a type II error discards one the data do support. Confidence intervals are item-level bootstraps over a single resampled item set shared by all models, so intervals are comparable across rows.

Hypothesis cards are scored by the fixed judge on six dimensions: novelty relative to the source claim, feasibility of the proposed test, support from the retrieved evidence, falsifiability, specificity, and risk of overclaiming. Higher risk scores indicate a greater risk of overclaiming and are inverted when calculating the weighted overall score. A run is complete when it exits cleanly and emits its report artifacts; cards from incomplete runs are excluded rather than partially scored.

Alongside the judge we record what the pipeline actually assembled for each card: the size of the source-claim ledger extracted from the paper, the number of retrieved passages from the paper itself and from independent literature, and how the evidence retrieval step labelled each item. These are properties of the run rather than opinions about it, which is what makes them useful for explaining the judge’s scores rather than merely correlating with them.

Judge scores are a measure of whether a hypothesis is well formed and anchored in its source, not of whether it is true. Nothing in this evaluation establishes that a generated hypothesis is biologically correct. Expert review, described next, is the human measure, and experimental test remains the only decisive one.

## 4. Results

We evaluated fourteen language models on two established benchmarks, and twelve of these were subsequently run through hypothesis generation on a single cancer-immunology paper, the IDO1 inhibition study of (Odunsi et al., 2022). Six models were hosted locally on open weights through Ollama on a single H200 GPU, and six were institution-hosted and accessed through Argo API gateway (Ding, 2026). Each model generated hypotheses across three independent replicates, yielding 36 runs and 256 hypothesis cards. Every card was scored by a fixed judge, Nemotron 3 Super 120B, which is not among the evaluated models and received the cards shuffled and unlabelled. Models covering less than 90% of either benchmark item set are excluded throughout rather than scored on partial coverage.

### 4.1. Benchmarks separate the models mainly on hypothesis validation

Table 1 and Figure 2 report both benchmarks. SciFact macro-F1 scores ranged from 0.79 to 0.89 across models. The best-performing local model, GPT-OSS 120B (0.856), outperformed four of the six hosted models. The relatively narrow score range limited differentiation between models.

**Figure 2.**
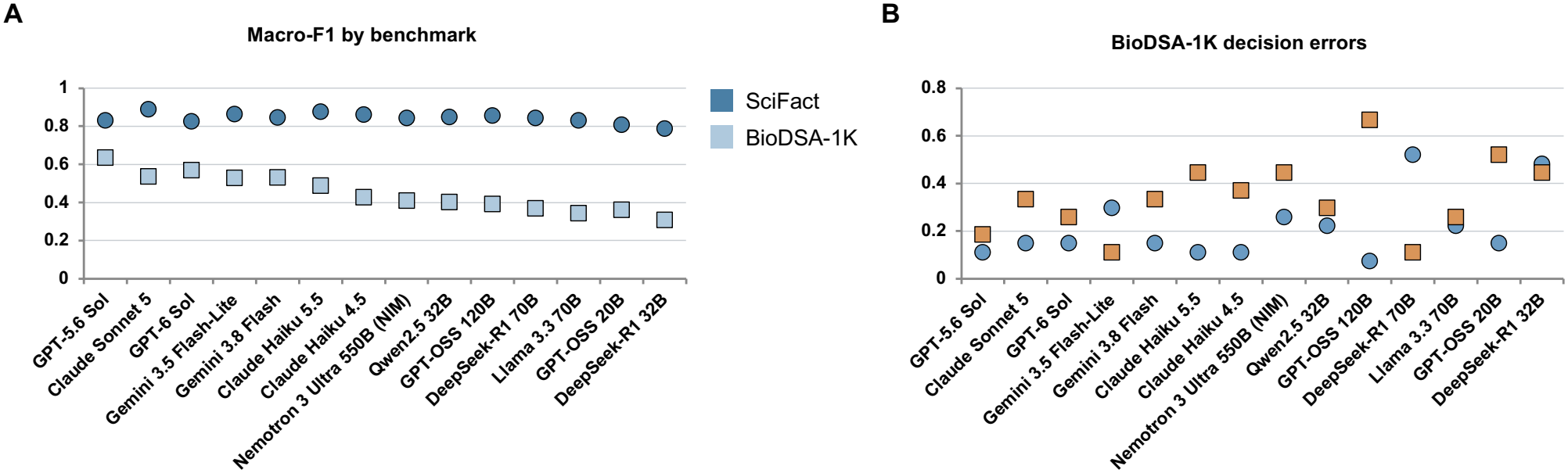
Benchmark performance and decision errors. (a), macro-F1 on SciFact (200 claim–abstract pairs, oracle abstracts) and BioDSA-1K (59 hypothesis-validation tasks over cBioPortal cohorts). (b), the decision errors macro-F1 aggregates away: type I is the rate of calling an unsupported hypothesis supported, type II the rate of missing a supported one. SciFact separates the models weakly (0.79–0.89) while BioDSA-1K spans 0.31–0.63, so the combined ranking is driven almost entirely by BioDSA-1K. Models are ordered by the mean of the two macro-F1 values, an order kept in every subsequent table and figure. Values and 95% bootstrap intervals are in Table 1.

**Table 1.**
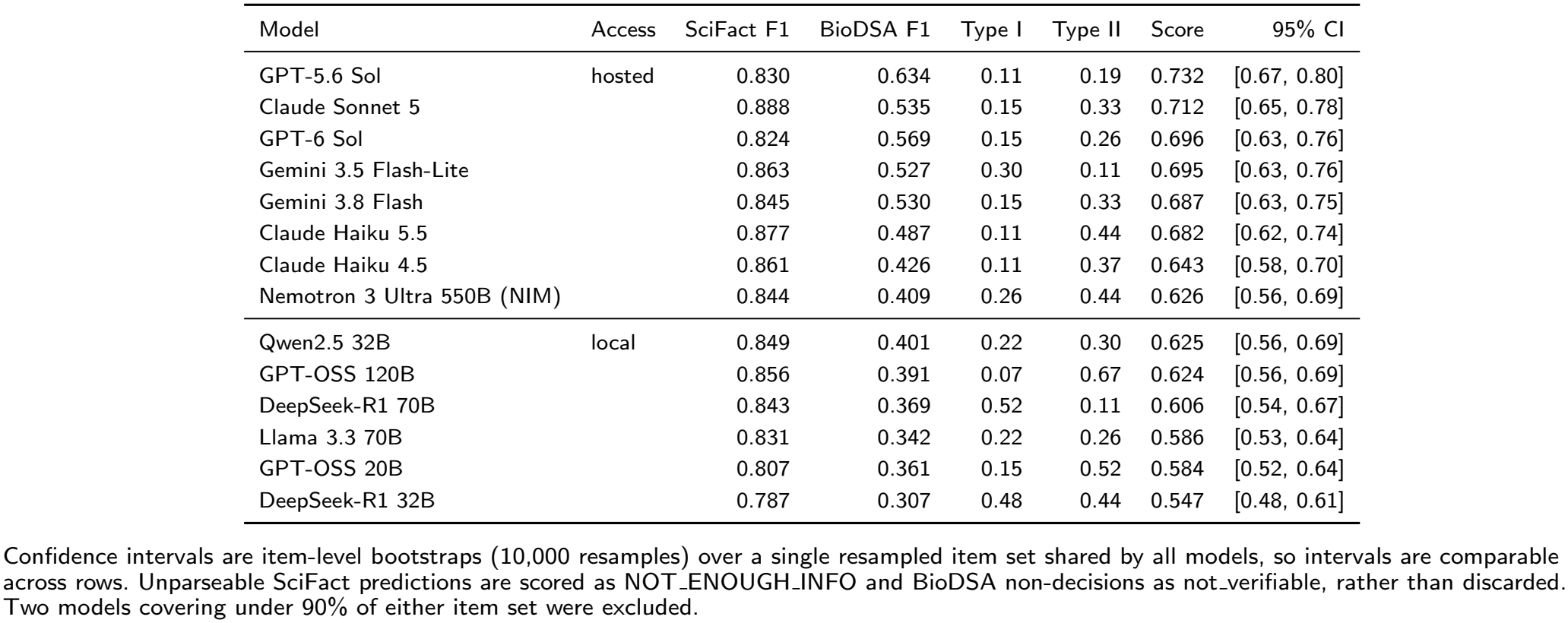
Benchmark performance. SciFact (200 claim–abstract pairs, oracle abstracts) and BioDSA-1K (59 hypothesis-validation tasks on cBioPortal cohorts). Score is the mean of the two macro-F1 values, and models are listed in descending Score throughout the paper. Type I is the rate of calling an unsupported hypothesis supported; Type II is the rate of missing a supported one. Lower is better for both error rates.

**Table 2.** Blinded judge scores. IDO1 hypothesis cards scored by one fixed judge (Nemotron 3 Super 120B, not among the evaluated models) at temperature 0 under rubric ms2026-judge-v1. Cards were shuffled across models and replicates, so no card could be attributed to its author. Models are listed in the order of Table 1; *n* is the number of cards scored per model.

| Model | Access | *n* | Overall | 95% CI | Novelty | Feasibility | Support | Falsifiability | Specificity | Risk |
|---|---|---|---|---|---|---|---|---|---|---|
| GPT-5.6 Sol | hosted | 28 | 0.651 | [0.63, 0.67] | 0.64 | 0.74 | 0.41 | 0.87 | 0.79 | 0.55 |
| Claude Sonnet 5 |  | 35 | 0.678 | [0.66, 0.69] | 0.72 | 0.82 | 0.42 | 0.87 | 0.80 | 0.58 |
| GPT-6 Sol |  | 19 | 0.634 | [0.61, 0.65] | 0.66 | 0.75 | 0.33 | 0.87 | 0.78 | 0.58 |
| Gemini 3.8 Flash |  | 17 | 0.678 | [0.65, 0.71] | 0.75 | 0.77 | 0.43 | 0.86 | 0.82 | 0.62 |
| Claude Haiku 5.5 |  | 20 | 0.693 | [0.67, 0.72] | 0.69 | 0.80 | 0.48 | 0.87 | 0.81 | 0.51 |
| Claude Haiku 4.5 |  | 33 | 0.673 | [0.66, 0.69] | 0.71 | 0.81 | 0.43 | 0.83 | 0.81 | 0.59 |
| Qwen2.5 32B | local | 15 | 0.609 | [0.58, 0.64] | 0.60 | 0.80 | 0.32 | 0.79 | 0.72 | 0.55 |
| GPT-OSS 120B |  | 20 | 0.634 | [0.62, 0.65] | 0.73 | 0.77 | 0.25 | 0.89 | 0.81 | 0.63 |
| DeepSeek-R1 70B |  | 16 | 0.621 | [0.60, 0.64] | 0.62 | 0.83 | 0.30 | 0.83 | 0.75 | 0.61 |
| Llama 3.3 70B |  | 18 | 0.559 | [0.54, 0.58] | 0.57 | 0.65 | 0.30 | 0.77 | 0.69 | 0.61 |
| GPT-OSS 20B |  | 18 | 0.584 | [0.57, 0.60] | 0.61 | 0.75 | 0.21 | 0.84 | 0.76 | 0.66 |
| DeepSeek-R1 32B |  | 17 | 0.586 | [0.55, 0.62] | 0.62 | 0.73 | 0.28 | 0.79 | 0.69 | 0.58 |

Overall is the weighted rubric score (support 0.22; novelty and falsifiability 0.18 each; feasibility and specificity 0.16 each; inverted risk 0.10), computed over all 256 cards. Risk is reported as scored, where a higher value means riskier. Intervals are card-level bootstraps within each model. These are judge assessments of hypothesis structure and grounding, not biological validation.

BioDSA-1K scores ranged from 0.307 to 0.634, showing greater variation across models than SciFact and contributing substantially to differences in the combined benchmark rankings. The task is more demanding in a specific respect: the model must analyse real cBioPortal cohort files and return a verdict, so it is assessed on reaching a defensible conclusion from data rather than on reading textual facts. GPT-5.6 Sol leads overall at 0.732, followed by Claude Sonnet 5 at 0.712, the latter on the strength of the highest SciFact score in the study (0.888). The best local model, Qwen 2.5 32B at 0.625, falls within 0.001 of the best hosted open-weight model, Nemotron 3 Ultra 550B at 0.626, despite running on a single GPU rather than behind an API.

The error split reveals a distinction that macro-F1 conceals. GPT-OSS 120B records the lowest type I error in the study (0.07) together with the highest type II error (0.67): it rarely endorses an unsupported hypothesis, yet misses two thirds of those the data support. DeepSeek-R1 70B exhibits the mirror pattern, at 0.52 and 0.11 respectively. The two models differ by only 0.018 in combined score and would appear near-equivalent from the ranking alone, although they are opposite kinds of instrument. A group screening candidates before committing bench time requires the first failure mode; a group mining a cohort for leads requires the second.

### 4.2. Judged quality separates hosted from local models only slightly

All 36 hypothesis runs completed, producing between 15 and 35 cards per model (Supplementary Table S2), and the judge scored all 256 cards without a single parse failure. Hosted models average 0.668 on the weighted rubric against 0.599 for local models, a difference of 0.069 (95% CI 0.041 to 0.098, bootstrapped over models rather than cards so that a prolific model cannot dominate the interval).

The gap is real but narrow, and it does not partition the field cleanly. GPT-OSS 120B, running locally on a single GPU, scores 0.634 and ties GPT-6 Sol exactly, exceeding it on novelty (0.73 against 0.66) and recording the highest falsifiability score in the study (0.89). Nor does the judged ordering follow the benchmark ordering: Claude Haiku 5.5 leads the judge table at 0.693 while ranking sixth on the benchmarks, and GPT-5.6 Sol, the benchmark leader, places fifth here. Adjudicating a claim written by someone else and composing a well-grounded claim are evidently distinct capabilities, which is why the two are reported separately.

Replicate scores typically varied by less than 0.02 from the model mean, limiting the interpretation of small differences between models.

### 4.3. Rubric dimensions diverge most on evidential support

The dimension scores are uneven, and in the same direction for all twelve models (Figure 3). Falsifiability averages 0.84 and specificity 0.77, while support averages 0.36; 27% of cards score below 0.3 on support. The best-supported model, Claude Haiku 5.5 at 0.48, still falls below every model’s falsifiability. The hypotheses name concrete entities and specify an experiment that would refute them, but the retrieved evidence does not establish them.

**Figure 3.**
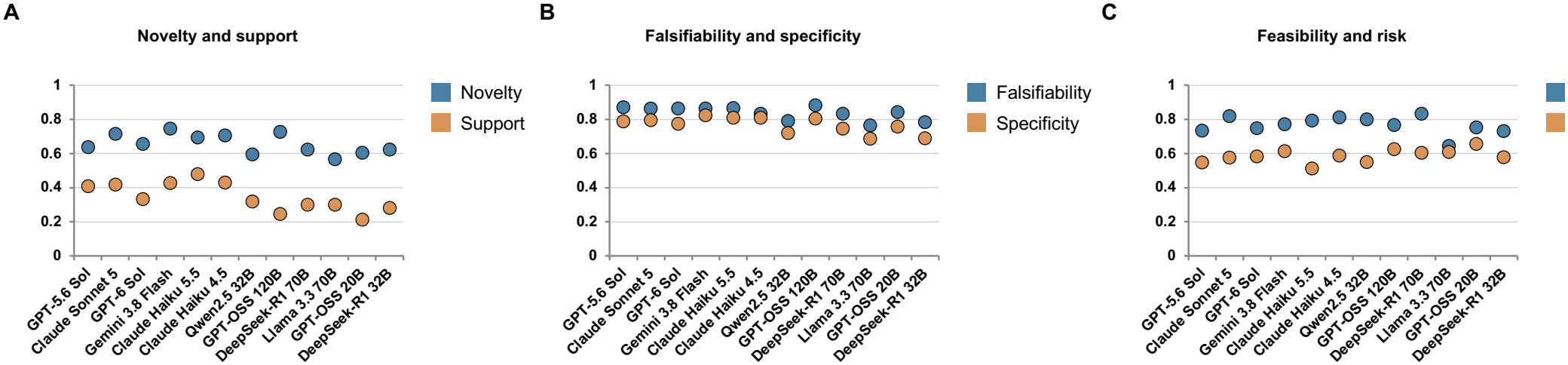
Blinded judge scores for IDO1 hypothesis cards. Dimensions are paired by the property each measures. Every point is one model, averaged over its three replicates; the two colours in a panel correspond to the two dimensions named in its heading, and all six share one 0–1 rubric scale. Models appear in the order of Table 1. A single fixed judge, Nemotron 3 Super 120B and not itself among the evaluated models, scored all 256 cards at temperature 0 under one rubric, with cards shuffled across models and replicates so that none could be attributed to its author. The first panel carries the central result: novelty sits well above support for every model, with no overlap between the two clouds. Risk is reported as scored, where a higher value means riskier, and enters the weighted overall score inverted.

The pattern holds across all twelve models, which suggests it reflects the pipeline rather than any individual system. Support also carries the largest weight in the rubric (0.22, fixed in advance), so the result is not an artefact of how the dimensions are combined. The following section examines what accounts for it.

### 4.4. Association between claim extraction and evidential support

Across all 36 runs, 82% to 99% of retrieved evidence items were labelled as neutral, while the proportion of supporting evidence did not exceed 11% for any model (Figure 4a-b). Most retrieved passages were related to the topic but neither supported nor contradicted the proposed hypothesis.

**Figure 4.**
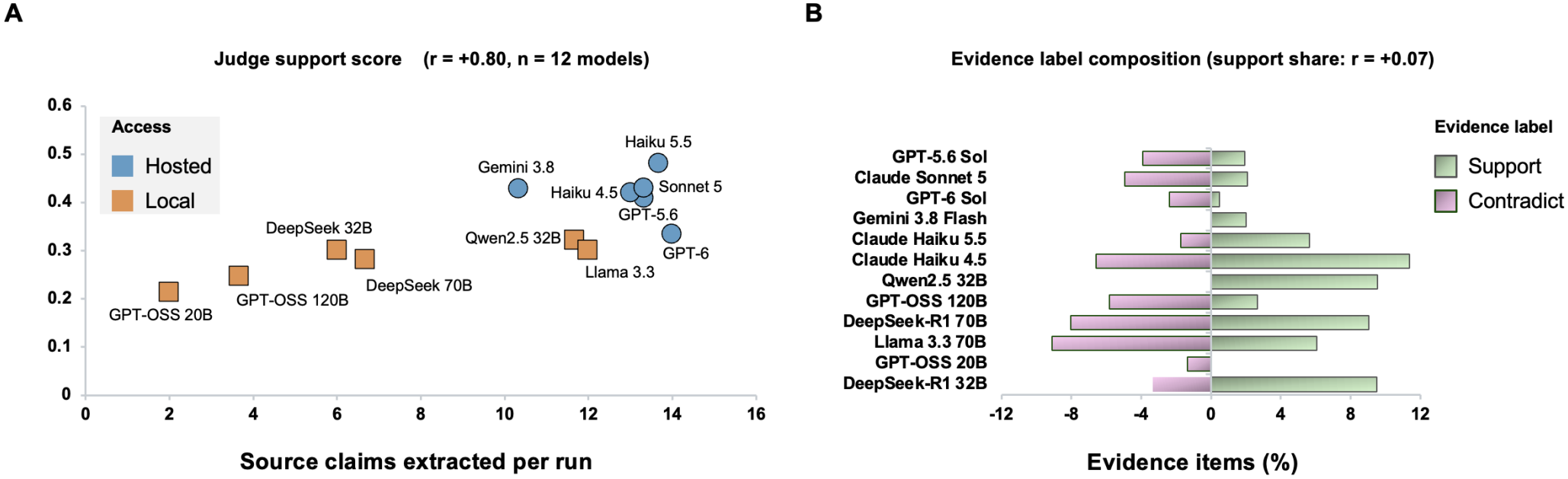
Judge Support score tracking. (a) mean judge support score against the number of source claims each model extracted per run (*r* = +0.80, twelve models). (b) the two informative evidence labels, diverging about zero; neutral labels account for 82–99% of retrieved evidence and are omitted so that the remainder is legible (*r* = +0.07 between the support-labelled share and the support score). Models in the right panel appear in the order of Table 1.

**Figure 5.**
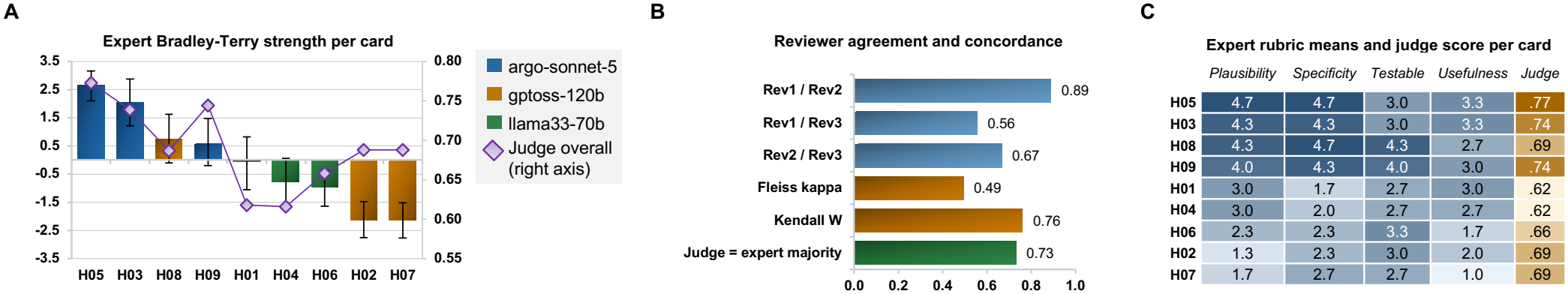
Blinded expert evaluation of IDO1 hypotheses. Three experts evaluated nine anonymized hypotheses (three each from Claude Sonnet 5, GPT-OSS 120B, and Llama 3.3 70B) across 27 cross-model comparisons (81 ballots, 9 ties). **A**, Expert Bradley–Terry preference scores with 95% bootstrap intervals, coloured by model. Purple diamonds indicate automated judge scores (right axis). Claude Sonnet 5 outperformed both open-weight models (*P <* 0.001 each). **B**, Inter-expert agreement (Fleiss’ *κ* and Kendall’s *W*) and agreement between the judge and expert majority. **C**, Mean expert rubric scores and automated judge scores, ordered by expert preference. Experts and the judge identified the same leading hypothesis and model, with moderate agreement across individual rankings (Spearman *ρ* = 0.46, *P* = 0.21, *n* = 9). Pairwise comparisons are provided in Supplementary Fig. S1.

Across the twelve models, the proportion of supporting evidence showed little correlation with the judge’s evidential support score (*r* = +0.07). Each model retrieved exactly eight passages from the source paper per hypothesis, eliminating variation in the number of source passages retrieved.

What does track support is how much of the paper each model converts into an explicit claim ledger before it begins generating. Ledger size ranges from 2.0 claims per run (GPT-OSS 20B) to 14.0 (GPT-6 Sol), and correlates with the judge’s support score at *r* = +0.80 (Figure 4a-b). The two lowest-support models, GPT-OSS 20B at 0.21 and GPT-OSS 120B at 0.25, extract the two smallest ledgers, 2.0 and 3.7 claims. The separation also runs along the access boundary more cleanly than any judged dimension does: hosted models extract 10.3 to 14.0 claims per run, local models 2.0 to 12.0.

Evidence retrieval is guided by the source claim assigned to each agent. GPT-OSS 120B achieved the highest falsifiability score (0.89) and the fourth-highest specificity score (0.81), yet ranked eleventh in evidential support (0.25), extracting an average of 3.7 claims per run. All twelve models achieved a claim-linkage score of 1.00, indicating that every hypothesis was linked to at least one source claim. However, the number of extracted claims varied substantially across models.

### 4.5. Blinded expert evaluation

Judge scores are automated assessments of structure and grounding, so whether they agree with domain judgement has to be asked separately. We selected the three highest-scoring cards from each of three models chosen to span the judge’s range (Claude Sonnet 5, GPT-OSS 120B and Llama 3.3 70B), relabelled them in shuffled order with no model identity attached, and asked domain experts to rate each card on plausibility, specificity, testability and usefulness and to make forced-choice comparisons between pairs drawn from different models. Three experts each completed the same 27 comparisons, giving 81 ballots, of which 9 (11%) were ties; preferences were fitted with the Davidson extension of Bradley–Terry, which models ties explicitly rather than discarding them, with 95% intervals from a nonparametric bootstrap over ballots.

The experts agreed with one another on 0.56 to 0.89 of the forced choices (Fleiss *κ* = 0.49), and their rubric rankings of the nine cards were concordant (Kendall’s *W* = 0.76). On the latent scale, Claude Sonnet 5 led both open-weight models (strength +1.65, 95% CI +1.13 to +2.48), beating Llama 3.3 70B by 2.24 and GPT-OSS 120B by 2.71 (bootstrap *P <* 0.001 for both); Llama 3.3 70B (*−*0.59) and GPT-OSS 120B (*−*1.06) were not separable (Δ = *−*0.47, *−*1.24 to +0.23).

The judge selected the same card as the expert majority on 19 of 26 decisive comparisons (73%, 95% Wilson CI 54–86%), and the two agreed on both the leading card and the leading system. Card-level agreement was looser (Spearman *ρ* = +0.46, *P* = 0.21, *n* = 9), largely because two cards that the judge scored mid-range on the weighted rubric, despite giving them its lowest support scores, were ranked last by the experts.

## 5. Discussion

The ability to generate scientifically meaningful hypotheses depends on both the quality of the proposed explanation and the evidence supporting it. Across twelve language models, OnKoLoop identified a consistent difference between these two capabilities. While the generated hypotheses achieved high scores for falsifiability (0.84) and specificity (0.77), evidential support remained comparatively low (0.36). This distinction is important in biomedical research, where a well-formulated and testable hypothesis may still require substantial supporting evidence before experimental resources are committed.

A key contribution of OnKoLoop is the ability to examine how individual stages of hypothesis generation contribute to the final output. Across all models, 82%–99% of retrieved evidence was classified as neutral. The proportion of supporting evidence showed little correlation with the judge’s evidential support score (*r* = +0.07), whereas the number of extracted source claims showed a strong positive correlation (*r* = +0.80). Since each extracted claim guides subsequent evidence retrieval, the initial representation of a scientific paper may influence the range of hypotheses and supporting evidence available to downstream agents.

These findings identify claim extraction as a promising target for improving biomedical hypothesis generation. The source-claim ledger provides an intermediate representation that researchers can inspect, refine, and extend before generating hypotheses. This creates an opportunity to incorporate domain expertise early in the reasoning process and assess how individual stages contribute to hypothesis quality. Future studies can systematically vary claim extraction and retrieval parameters to determine their respective contributions to evidential support.

The competitive performance of locally hosted models has practical implications for biomedical research. Although hosted models achieved higher mean hypothesis scores (difference of 0.069, 95% CI 0.041–0.098), individual local models performed comparably to some hosted models. The best-performing local model scored within 0.001 of the best hosted open-weight model on the combined benchmarks. GPT-OSS 120B matched the overall hypothesis score of GPT-6 Sol and achieved the highest falsifiability score across all models. The ability to perform these analyses locally is particularly valuable for research involving unpublished findings, institutional datasets, and sensitive biomedical information.

Our results also demonstrate the importance of selecting models according to the scientific objective. GPT-OSS 120B and DeepSeek-R1 70B differed by only 0.018 in their combined benchmark scores but showed contrasting error profiles. GPT-OSS 120B rarely accepted unsupported hypotheses (type I error, 0.07) but missed a substantial proportion of supported hypotheses (type II error, 0.67). DeepSeek-R1 70B showed the opposite pattern. A lower false-positive rate may be preferable when experimental validation is resource-intensive, whereas greater sensitivity may be useful during exploratory screening. These differences provide a practical basis for selecting models according to the requirements of individual research tasks.

The scientific utility of OnKoLoop is illustrated by the competing hypotheses generated from the IDO1 inhibition study (Odunsi et al., 2022). Both the expert Bradley–Terry analysis (+2.67, 95% CI 2.10–3.16) and the automated judge (0.773) ranked H05 first. H05 proposes that compensatory NAD^+^ biosynthesis through the de novo and Preiss–Handler pathways may explain why NAMPT inhibition with FK866 failed to improve tumor control. Independent studies of NAMPT inhibitor resistance provide a biological rationale for this mechanism, including evidence from ovarian cancer models (Piacente et al., 2017; Ghanem et al., 2026; Guo et al., 2017). This explanation extends beyond the mechanisms directly examined in the source paper.

The second-ranked hypothesis, H03, offers an alternative interpretation of the same observation. It proposes that FK866 reduced NAD^+^ levels but adversely affected effector CD8^+^ T cells. Together, H03 and H05 illustrate how a single experimental observation can lead to competing mechanistic explanations with distinct and experimentally testable predictions (Supplementary Section S2). Identifying such alternatives can help researchers prioritize experiments that distinguish between plausible mechanisms, particularly when existing findings are inconclusive.

The independent literature supporting H05 was identified during subsequent literature review. This example illustrates the value of preserving the evidence associated with each hypothesis, allowing researchers to distinguish between the biological plausibility of a proposed mechanism and the evidence available during generation. It also provides a direct opportunity to improve literature retrieval and incorporate expert feedback into subsequent iterations of the framework.

Blinded expert evaluation further demonstrated the potential of automated scoring for hypothesis prioritization. The automated judge agreed with the expert majority in 73% of decisive comparisons and identified the same leading hypothesis and model. Differences in individual hypothesis rankings highlight the complementary roles of automated evaluation and domain expertise. Automated scoring can assist researchers in prioritizing candidates for detailed scientific review, while domain experts provide the biological context needed to assess their relevance and experimental feasibility.

The modular design of OnKoLoop allows individual agents, language models, retrieval methods, and evaluation criteria to be independently examined and extended. Separating hypothesis generation from scoring also simplifies deployment on shared computing infrastructure and enables consistent evaluation across models. Future comparisons with frameworks such as Biomni (Huang et al., 2026) and open implementations of the AI co-scientist (Gottweis et al., 2026), using matched prompts and output requirements, will help distinguish the contributions of the underlying models and the framework itself.

The present study focused on hypothesis generation and evidence grounding using a single cancer-immunology study, complemented by two established benchmarks. This controlled setting enabled direct comparisons across models and detailed examination of individual reasoning stages. Extending the evaluation to additional disease contexts, source documents, and independent judges will help establish the generalizability of these findings. Larger expert evaluations and controlled studies of claim extraction will further clarify the relationship between source representation and hypothesis quality. The integration of computational testing and subsequent experimental validation represents the next stage of this work.

OnKoLoop provides a systematic approach to exploring alternative explanations for published scientific findings. Its central contribution is the ability to connect each proposed hypothesis to its source claims, supporting and contradicting evidence, and proposed experimental tests. By making these relationships explicit and independently measurable, OnKoLoop enables researchers to identify gaps in evidence, compare competing mechanisms, and determine which scientific questions warrant further investigation. Combined with its locally deployable architecture, this framework offers a practical foundation for iterative, evidence-guided scientific discovery in oncology and other biomedical domains.

## Reproducibility

The implementation is available at https://github.com/pallavisurana1/OnKoLoop: PyPi onkoloop package, conda environments, tutorial notebooks and the evaluation scripts. This consists of the manuscript experiments, tutorials along with skills .MD to be implemented with other agentic systems.

## Acknowledgments

We thank the domain experts at University of Chicago, U.Chicago Cancer Center and Argonne National Lab who reviewed the hypotheses. Local-model runs were conducted on institutional hardware, NVIDIA H200, A100s GPUs, and the hosted models were reached through an Argo API at Argonne National Laboratiry. No proprietary or controlled-access datasets were used, and no unpublished material was sent to any hosted endpoint.

## Author contributions statement

P.S., R.K.M. and K.O. conceived the study. S.K.N. and N.G. contributed to ideation and early development. A.C. contributed to benchmarking and testing. T.N.N. and A.R. reviewed the proposed research directions and provided project support. P.S. implemented the pipeline, ran the experiments, performed the analysis and wrote the manuscript. K.O. and S.K. provided clinical and cancer-biology expertise and performed the blinded expert review of generated hypotheses with other immunology experts from the UChicago Cancer Center. R.K.M. and K.O. supervised the work. All authors read and approved the final manuscript.

