## Supplementary Information for "OnKoLoop: A Multi-Agent Framework for Evidence-Grounded Hypothesis Generation in Oncology"

### Supplementary material

**OnKoLoop: An Oncology Knowledge Loop for Multi-Agent Search and Validation of Alternative Hypotheses**

#### S1 Extended related work

##### S1.1 Automated Hypothesis Generation and Scientific Reasoning

Existing systems for automated scientific reasoning can be broadly grouped into executable-experiment and literature-grounded approaches. Executable-experiment systems, including AutoScientist (Gao et al., 2026) and STELLA (Valmeekam et al., 2024), generate hypotheses and evaluate them through computational experiments such as model training, simulation, or validation-metric comparison. These systems demonstrate the value of connecting scientific reasoning to measurable outcomes, but they often operate within predefined experimental spaces and may depend on dynamically generated analysis code.

Literature-grounded systems, such as HypoGeniC (Zhou et al., 2024) and HypoRefine (Liu et al., 2024), derive hypotheses from observed data patterns, task examples, or scientific-paper summaries. Their outputs are commonly evaluated using predictive accuracy, expert assessment, or crowdsourced judgments. However, these approaches generally emphasize the quality of the final hypotheses rather than the complete trajectory through which alternatives are proposed, rejected, revised, and tested.

Related efforts address both architecture and evaluation. For instance, BioR5 proposes a three-layer architecture for biological reasoning in scientific AI (Ding et al., 2025) whereas, LifeSciBench evaluates language models on realistic, expert-level life-science tasks (Liu et al., 2026), and GeneBench-Pro targets *multistage* statistical reasoning in genomics and translational biomedicine (Li and Ho, 2026). This is the setting in which an early-stage error propagates into a result that remains internally consistent and therefore appears correct. Kirgis et al. (2026) examine through case studies whether agents can conduct genuinely open-ended research. Together these suggest that benchmark performance and reliable end-to-end execution are distinct properties, motivating evaluation of each stage of an analysis rather than of its output alone.

##### S1.2 Multi-Agent Coordination

Multi-agent systems such as LaMAS (Vig et al., 2025) and AutoScientist (Gao et al., 2026) distribute scientific tasks across specialized agents and coordinate their activities through shared state. This organizational structure allows individual agents to assume distinct roles, exchange intermediate results, and collectively refine candidate solutions without relying exclusively on a single centralized reasoning process. OnKoLoop follows this pattern and additionally retains each stage's inputs and outputs as structured run artifacts, which is what makes the per-stage metrics in the Results of the main text computable as evidence and provenance graphs.

##### S1.3 Retrieval-Augmented Generation and Evidence Grounding

Retrieval-augmented generation (RAG) systems retrieve external documents or passages to ground language-model outputs in relevant source material (Lewis et al., 2020; Borgeaud et al.,

2022). In conventional RAG pipelines, the retrieved content is primarily provided as additional context for generation, but the relationship between individual passages and generated claims is not always explicitly represented. OnKoLoop makes that relation explicit by recording which extracted source claim each hypothesis is assigned to, which is what the claim-linkage metric measures.

#### S1.4 Reproducible Workflow Execution and Scientific Provenance

Reproducibility remains a central challenge for agentic scientific systems that generate analysis code dynamically. Ad hoc scripts can be difficult to reproduce because their dependencies, tool versions, parameters, and execution environments may not be consistently recorded. Workflow platforms such as Galaxy and Nextflow/nf-core address these limitations by representing analyses as structured sequences of versioned tools with automatically recorded parameters, datasets, and execution histories (The Galaxy Community, 2026; Ewels et al., 2020). OnKoLoop routes standard analyses to these platforms rather than to generated code wherever a compatible tool exists.

#### S1.5 Local and Confidential Agentic Systems

Most contemporary agentic systems rely on externally hosted language-model services. Although these services provide strong reasoning capabilities, their use can introduce financial, privacy, and data-governance concerns when prompts contain unpublished manuscripts, proprietary results, or sensitive biomedical data. Local language-model inference offers an alternative in which documents and intermediate reasoning artifacts remain within the laboratory's computational environment (Ollama Team, 2023; Karim et al., 2025). OnKoLoop takes this option as its default and reports the features of doing so.

### S2 Detailed evaluation of the highest-ranked hypothesis (H05)

Hypothesis H05 was generated by Claude Sonnet 5 (argo-sonnet-5, replicate 2) through the agent assigned the “Biochemist” role, using the IDO1 inhibition study by Odunsi et al. (2022). The original hypothesis (ID: `b4e715a0-941a-4b70-8ae4-9298be98cad5`) is reproduced verbatim below.

> FK866 failed to rescue tumor control because blocking the NAMPT salvage arm alone is insufficient to lower total tumor $NAD^+$, as compensatory flux through the de novo (tryptophan-to-quinolinic acid) and Preiss–Handler (nicotinic acid) $NAD^+$ synthesis pathways maintains the immunosuppressive $NAD^+$ pool despite NAMPT inhibition.

#### S2.1 Expert and automated evaluation of H05

Table S1: Card H05 against the next-best card on each criterion.

| Criterion | H05 | Next best |
| --- | --- | --- |
| Expert Bradley–Terry strength | +2.67 (2.10 to 3.16) | H03, +2.04 (1.22 to 2.87) |
| Expert rubric composite (1–5) | 3.92 | H08, 4.00 |
| Judge overall score | 0.773 | H09, 0.744 |
| Head-to-head record | 8 of 9 presented pairs | — |

H05 is the only card ranked first by both the blinded human judges and the expert Bradley–Terry fit, and the only card on which all three reviewers agreed in every comparison it entered

(Table S1). Plausibility and specificity are 4.7 out of 5; testability is the weak point at 3.0. Rev3 noted that the source of tumor $NAD^+$ cannot be resolved from the in vivo experiment alone, and proposed beginning in vitro with precursor-loaded cancer cells before any in vivo dose-escalation.

The runner-up, H03 (also argo-sonnet-5), proposes the opposite reading of the same null result: that FK866 did lower $NAD^+$, at an on-target cost to effector $CD8^+$ T cells. H03 and H05 are mutually exclusive explanations of one experiment, and the test below discriminates between them, which is why both are carried into the **Discussion** rather than the winner alone.

#### S2.2 Biological credibility

The mechanism is an inference beyond the paper. Odunsi et al. (2022) report that IDO1 blockade with epacadostat elevates $NAD^+$ biosynthesis in the tumor microenvironment, that all three synthesis routes show enzyme upregulation at day 15 (*NMNAT, NAPRT, NADSYN*), and that adding FK866 to epacadostat did not improve tumor control in IE9mp1-mIDO1 mice. The card proposes that the de novo and Preiss–Handler routes compensate for the blocked salvage arm.

Compensation of this kind is an established resistance mechanism for NAMPT inhibitors, and has been shown in ovarian cancer models specifically. On the Preiss–Handler arm, NAPRT is amplified and overexpressed in a subset of cancers including ovarian; silencing it or inhibiting it with 2-hydroxynicotinic acid sensitizes ovarian xenografts to FK866, while NAPRT overexpression confers resistance (Piacente et al., 2017), and withdrawing nicotinic acid from the medium reproduces that sensitization in NAPRT-expressing ovarian, pancreatic, breast and colorectal lines (Ghanem et al., 2026). On the de novo arm, a NAMPT-inhibitor-resistant HT1080 line overexpressed QPRT, exogenous quinolinic acid rescued cytotoxicity, and QPRT knockdown partially restored sensitivity (Guo et al., 2017). Both routes recur across the resistance literature (Redler et al., 2025) and in glioblastoma, where NAD salvage capacity determines response to NAMPT inhibition (Perryman et al., 2024).

The hypothesis the experts preferred is therefore one whose mechanism is supported by independent, pre-existing pharmacology literature, including evidence in the same tumor type, but which the source paper did not delve into.

#### S2.3 Decisive test on H05 card

Targeted LC-MS of bulk tumor $NAD^+$ together with pathway-specific precursors (quinolinic acid for de novo; nicotinic acid and NMN for Preiss–Handler and salvage) in EPA+FK866 versus EPA+vehicle IE9mp1-mIDO1 tumors. Near-baseline $NAD^+$ despite NAMPT blockade supports H05; substantially reduced $NAD^+$ with unchanged T cell suppression supports the purinergic model of the source paper, and H03. The literature above suggests an extension: add 2-hydroxynicotinic acid or a QPRT inhibitor to FK866 and ask whether tumor control is rescued?

#### S2.4 Limitations of automated evidence retrieval

Of the eleven evidence items retrieved for H05, eight originated from the source paper and three were recommended by Semantic Scholar. The three external articles addressed follicular lymphoma, IDH-mutant astrocytoma, and cutaneous T-cell lymphoma. None directly supported the proposed mechanism. The independent supporting literature discussed above was not retrieved by OnKoLoop.

This example illustrates how a biologically plausible hypothesis may receive a low evidential support score when relevant literature is missing from the retrieved evidence.

### S3 Expert pairwise comparisons

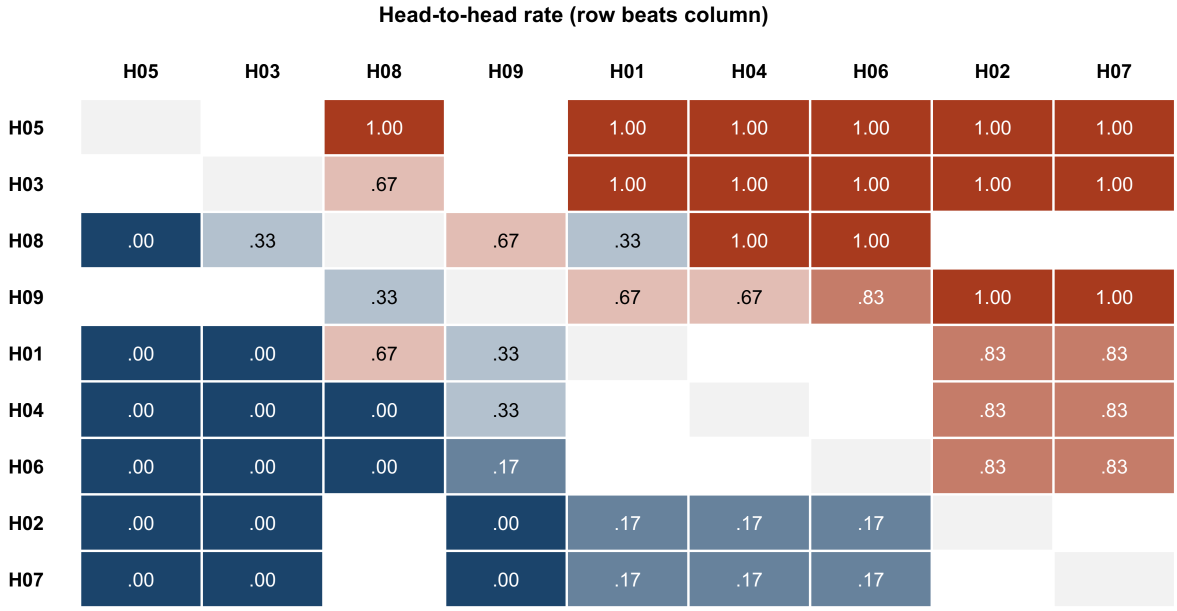

**Head-to-head rate (row beats column)**

| | H05 | H03 | H08 | H09 | H01 | H04 | H06 | H02 | H07 |
|---|---|---|---|---|---|---|---|---|---|
| **H05** | | | 1.00 | | 1.00 | 1.00 | 1.00 | 1.00 | 1.00 |
| **H03** | | | .67 | | 1.00 | 1.00 | 1.00 | 1.00 | 1.00 |
| **H08** | .00 | .33 | | .67 | .33 | 1.00 | 1.00 | | |
| **H09** | | | .33 | | .67 | .67 | .83 | 1.00 | 1.00 |
| **H01** | .00 | .00 | .67 | .33 | | | | .83 | .83 |
| **H04** | .00 | .00 | .00 | .33 | | | | .83 | .83 |
| **H06** | .00 | .00 | .00 | .17 | | | | .83 | .83 |
| **H02** | .00 | .00 | | .00 | .17 | .17 | .17 | | |
| **H07** | .00 | .00 | | .00 | .17 | .17 | .17 | | |

Figure S1: **Expert head-to-head win rates for the nine IDO1 hypothesis cards.** Each cell gives the fraction of the three expert ballots in which the row card was preferred over the column card, with ties counted as half a win (hence values in sixths). Cells are complementary across the diagonal (row $i$, column $j = 1 -$ row $j$, column $i$). Red shading marks row wins and blue marks row losses. Blank cells are same-model pairs, which were not presented, leaving 27 cross-model pairs. Cards are ordered by expert Bradley–Terry strength as in Fig. 5A. H05 and H03 win every comparison they enter. H02 and H07 win none outright, which places them last in expert rank despite mid-range judge scores.

Table S2: **IDO1 hypothesis generation inventory.** Each model ran three independent replicates on the same source paper. Claim link is the fraction of cards citing at least one source claim extracted from the paper; Claims is the mean size of the run's source-claim ledger.

| Model | Access | Reps | Cards | Per run | Range | Claim link | Claims |
|---|---|---|---|---|---|---|---|
| GPT-5.6 Sol | hosted | 3 | 28 | 9.3 | 8–11 | 1.00 | 13.3 |
| Claude Sonnet 5 | | 3 | 35 | 11.7 | 11–12 | 1.00 | 13.0 |
| GPT-6 Sol | | 3 | 19 | 6.3 | 6–7 | 1.00 | 14.0 |
| Gemini 3.8 Flash | | 3 | 17 | 5.7 | 5–6 | 1.00 | 10.3 |
| Claude Haiku 5.5 | | 3 | 20 | 6.7 | 6–8 | 1.00 | 13.7 |
| Claude Haiku 4.5 | | 3 | 33 | 11.0 | 11–11 | 1.00 | 13.3 |
| Qwen2.5 32B | local | 3 | 15 | 5.0 | 5–5 | 1.00 | 11.7 |
| GPT-OSS 120B | | 3 | 20 | 6.7 | 6–7 | 1.00 | 3.7 |
| DeepSeek-R1 70B | | 3 | 16 | 5.3 | 4–6 | 1.00 | 6.0 |
| Llama 3.3 70B | | 3 | 18 | 6.0 | 6–6 | 1.00 | 12.0 |
| GPT-OSS 20B | | 3 | 18 | 6.0 | 6–6 | 1.00 | 2.0 |
| DeepSeek-R1 32B | | 3 | 17 | 5.7 | 5–6 | 1.00 | 6.7 |

Peter Kirgis, Sayash Kapoor, Andrew Schwartz, Stephan Rabanser, David Africa, Konstantinos Voudouris, Viet Nguyen, Toby Pilditch, Magda Dubois, Harry Coppock, Cozmin Ududec, Nitya Nadgir, Matilda Orona, Tilman Bayer, Derrick Chan-Sew, Yue Ling, Abhishek Shetty, Helen Toner, Gillian Hadfield, Seth Lazar, Steve Newman, Shoshannah Tekofsky, Rishi Bommasani, and Arvind Narayanan. Can AI agents conduct open-ended AI research? Early evidence from two case studies. *arXiv preprint arXiv:2607.27191*, 2026.

Patrick Lewis, Ethan Perez, Aleksandra Piktus, Fabio Petroni, Vladimir Karpukhin, Naman Goyal, Heinrich Küttler, Mike Lewis, Wen-tau Yih, Tim Rocktäschel, Sebastian Riedel, and Douwe Kiela. Retrieval-augmented generation for knowledge-intensive NLP tasks. In *Advances in Neural Information Processing Systems (NeurIPS)*, 2020.

Jeremiah H. Li and Andrew J. Ho. GeneBench-Pro: Evaluating multistage statistical reasoning in genomics, quantitative biology, and translational biomedicine. *bioRxiv*, pages 2026–06, 2026.

Amelia Liu, Andrew Ho, Anne Marie Droste, David Martin, Edmund Wong, Edward Zhou, Isabelle Zhou, Joshua Park, Joy Jiao, Katie-Rose Skelly, et al. LifeSciBench: Evaluating language models on realistic, expert-level tasks in the life sciences. *OpenAI preprint*, 2026.

H. Liu, Y. Zhou, M. Li, C. Yuan, and C. Tan. Literature meets data: A synergistic approach to hypothesis generation. *arXiv preprint arXiv:2410.17309*, 2024.

Kunle Odunsi, Feng Qian, Amit A. Lugade, Han Yu, Melissa A. Geller, Steven P. Fling, Judith C. Kaiser, Andreanne M. Lacroix, Leonard D'Amico, Nirasha Ramchurren, Chihiro Morishima, Mary L. Disis, Lucas Dennis, Patrick Danaher, Sarah Warren, Van Anh Nguyen, Sudharshan Ravi, Takemasa Tsuji, Spencer Rosario, Wenjuan Zha, Alan Hutson, Song Liu, Shashikant Lele, Emese Zsiros, A. J. Robert McGray, Jessie Chiello, Richard Koya, Thinle Chodon, Carl D. Morrison, Vasanta Putluri, Nagireddy Putluri, Donald E. Mager, Rudiyanto Gunawan, Martin A. Cheever, Sebastiano Battaglia, and Junko Matsuzaki. Metabolic adaptation of ovarian tumors in patients treated with an IDO1 inhibitor constrains antitumor immune responses. *Science Translational Medicine*, 14(636):eabg8402, 2022. doi: 10.1126/scitranslmed.abg8402.

Ollama Team. Ollama: Get up and running with large language models. https://ollama.com, 2023. Computer software.

Richard Perryman, Tsz Wing Chau, John De-Felice, Kevin O'Neill, and Nelofer Syed. Distinct capabilities in NAD metabolism mediate resistance to NAMPT inhibition in glioblastoma. *Cancers*, 16(11):2054, 2024. doi: 10.3390/cancers16112054.

Francesco Piacente, Irene Caffa, Silvia Ravera, Giovanna Sociali, Mario Passalacqua, Valerio G. Vellone, Pamela Becherini, Daniele Reverberi, Fiammetta Monacelli, Alberto Ballestrero, Patrizio Odetti, Antonia Cagnetta, Michele Cea, Aimable Nahimana, Michel Duchosal, Santina Bruzzone, and Alessio Nencioni. Nicotinic acid phosphoribosyltransferase regulates cancer cell metabolism, susceptibility to NAMPT inhibitors, and DNA repair. *Cancer Research*, 77(14):3857–3869, 2017. doi: 10.1158/0008-5472.CAN-16-3079.

Jansen Redler, Ariana E. Nelson, and Christine M. Heske. Mechanisms of resistance to NAMPT inhibitors in cancer. *Cancer Drug Resistance*, 2025. doi: 10.20517/cdr.2024.216.

The Galaxy Community. Galaxy for accessible, reproducible, and collaborative data analyses: 2026 update. *Nucleic Acids Research*, 54(W1):W105–W116, July 2026. doi: 10.1093/nar/gkag469. URL https://doi.org/10.1093/nar/gkag469.

K. Valmeekam, A. Goldstein, V. Parekh, and S. Xiang. STELLA: Structured learning for scientific discovery. In *Proceedings of the International Conference on Learning Representations (ICLR)*, 2024.

J. Vig, A. Simpkins, S. Sap, and Y. Katz. Language agents as multi-agent systems. In *Proceedings of the ICLR Workshop on Multi-Agent Learning*, 2025.

Y. Zhou, H. Liu, T. Srivastava, H. Mei, and C. Tan. Hypothesis generation with large language models. *arXiv preprint arXiv:2404.04326*, 2024.
